# Spatial recompartmentalization of the post-septic liver primes early fibrogenic remodeling

**DOI:** 10.64898/2026.12.08.772203

**Authors:** Na Liu, Dhruv Khatri, Mohamed Albadry, Oliver Sommerfeld, Uta Dahmen, Laura Villacorta, Vladimir Benes, Nikolaus Gaßler, Michael Bauer, Marc Thilo Figge, Handan Melike Dönertaş, Adrian Tibor Press

## Abstract

**Background and aims:** Sepsis can trigger persistent liver dysfunction beyond the acute infectious phase, but the spatial mechanisms linking inflammation to maladaptive hepatic remodeling remain poorly defined. We hypothesized that polymicrobial sepsis disrupts canonical hepatic zonation and promotes localized fibroinflammatory remodeling during post-septic recovery.

**Approach and results:** Using Visium spatial transcriptomics, we profiled liver from mice 7 days after infection, when bacterial clearance had been achieved but histologic injury and early fibrotic remodeling persisted (sham n = 3, sepsis n = 5). Sepsis was associated with a marked collapse of central-to-portal transcriptional zonation, including broad suppression of metabolic, homeostatic, and xenobiotic programs. Spatial deconvolution and co-expression analysis revealed pericentral hepatocyte depletion together with expansion of Kupffer cells, hepatic stellate cells, and other non-parenchymal populations. Pathways and ligand-receptor analyses showed a shift away from homeostatic and regenerative signaling, including attenuation of endothelial- and niche-derived Wnt interactions, toward inflammatory and pro-fibrotic communication networks enriched for Spp1-, TGF-β-, and matrix-associated signaling. These changes localized to distinct periportal and pericentral remodeling niches, indicating coordinated spatial rewiring of the post-septic liver microenvironment.

**Conclusions:** Polymicrobial sepsis persistently reprograms the hepatic lobule after microbiologic clearance, displacing normal metabolic zonation with spatially organized inflammatory and fibrogenic signaling states. These findings provide a spatial framework for post-septic liver remodeling and identify candidate intercellular pathways that may contribute to maladaptive hepatic repair.

## Introduction

Sepsis-associated liver injury (SALI) is a frequent complication of severe infection, affecting up to 46% of septic patients and contributing to short- and long-term mortality.^1-3^ Although the acute molecular response associated with SALI, including hypoxia response, metabolic reprogramming, and dysregulation of innate immune pathways, has been increasingly characterized, the mechanisms underlying the transition from acute hepatic injury to persistent post-infectious dysfunction remain undefined.^4^ The clinical significance of this unresolved problem is illustrated by the Prospective Human Activated Protein C Worldwide Evaluation in Severe Sepsis and Septic Shock (PROWESS-SHOCK) trial, which enrolled 1,697 patients and reported new or worsening liver dysfunction in 26% of participants, an outcome associated with increased 180-day mortality.^5,6^ However, currently available circulating biomarkers^7^ do not reliably identify patients at risk of progressing to persistent hepatic dysfunction, underscoring the need to better understand the mechanisms governing hepatic recovery after sepsis.^8,9^ Although recent single-cell studies have provided important insights into the acute intrahepatic response to sepsis, including the heterogeneity of liver sinusoidal endothelial cells (LSECs), macrophages, and neutrophils,^10-12^ the spatial organization of hepatic tissue remodeling during post-acute recovery remains unclear.

This knowledge gap is particularly important given the intrinsically spatial organization of hepatic function.^13,14^ The liver lobule is structured by gradients of oxygen, nutrients, and morphogens along the porto-to-central axis,^15,16^ which establish metabolic zonation and enable hepatocytes in periportal and pericentral regions to perform distinct biosynthetic, metabolic, detoxification, and immune-related functions.^17,18^ The maintenance of this zonated architecture depends not only on hepatocyte-intrinsic transcriptional programs,^19,20^ but also on coordinated interactions with non-parenchymal cell populations, including LSECs, Kupffer cells, and hepatic stellate cells (HSCs).^21,22^ In particular, niche-derived morphogenic signals, including Wnt-associated pathways and other stromal cues, are essential for maintaining regional hepatocyte identity and functional compartmentalization across the lobule.^23,24^ Systemic inflammatory stress may disrupt these local signaling gradients, thereby compromising tissue organization and coordinated repair. However, the extent to which sepsis alters these spatially organized regulatory networks, and the consequences of hepatic remodeling during recovery, remain unclear.

Evidence from chronic liver diseases, including fibrosis^25-27^ and non-alcoholic steatohepatitis,^28,29^ suggests that disruption of physiological zonation can promote the emergence of spatially restricted fibroinflammatory microenvironments. These observations raise the possibility that injury-driven reorganization of the hepatic lobule generates distinct disease-associated compartments, a process we refer to as recompartmentalization. Such microenvironments may comprise activated HSCs, macrophages, and endothelial cells, whose coordinated interactions contribute to local matrix remodeling and tissue adaptation. More broadly, hepatic injury across different disease aetiologies shows pronounced spatial heterogeneity, with distinct zonal susceptibilities and compartmentalised repair responses.^30,31^ Experimental and translational studies further indicate that unresolved hepatic injury can give rise to persistent tissue-remodeling states that favor fibrogenic progression rather than restoration of the original tissue architecture.^32,33^ Whether acute polymicrobial sepsis similarly drives spatially organized microenvironmental remodeling during the post-infectious phase, however, remains unknown.

We hypothesized that polymicrobial sepsis disrupts physiological hepatic zonation and promotes spatially organized fibroinflammatory remodeling through altered interactions between stromal and parenchymal compartments. To investigate this, we used spot-resolved spatial transcriptomics to generate a spatial molecular atlas of the murine liver during the early post-infectious phase of sepsis. Specifically, we aimed to: i) characterize sepsis-associated alterations in zonation-related transcriptional programs along the portal-to-central axis, ii) identify spatially localized inflammatory and fibrogenic remodeling niches, and iii) delineate intercellular signaling networks associated with post-infectious hepatic remodeling. Our analyses revealed substantial disruption of metabolic zonation, increased representation of non-parenchymal cell-associated transcriptional programs and altered spatial patterns of inflammatory and profibrotic signaling, despite microbiologic clearance. Together, these findings provide a spatial framework for understanding how sepsis reshapes the hepatic microenvironment beyond the acute infectious phase.

## Methods

### Animal model and sample collection

All animal procedures were approved by the relevant authorities (UKJ-23-003; 2019-1413-Material). Polymicrobial sepsis was induced in 8–12-week-old C57BL/6J mice using a peritoneal contamination and infection model with human fecal slurry prepared in sterile Ringer solution (n = 14). Sham-treated mice served as controls (n = 8). Standardized supportive care, comprising oral Metamizole and subcutaneous Meropenem, was initiated 6 hours after infection and continued until day 5, in accordance with the MQTiPSS recommendations. Disease progression was monitored by clinical scoring, body weight and temperature. Blood samples were collected 24 hours after infection, and surviving animals underwent terminal collection of blood, liver, and spleen on day 7.

### Histology and spatial transcriptomics

Liver sections were processed for hematoxylin and eosin and Sirius red staining using standardized histological procedures. Immune cell infiltration and collagen deposition were assessed by digital image analysis. Spatial transcriptomic profiling was performed on formalin-fixed, paraffin-embedded liver sections from selected male sham-operated (n = 3) and septic (n = 5) mice using the 10x Genomics Visium CytAssist FFPE platform. Libraries were sequenced on an Illumina NovaSeq 6000.

### Bioinformatics and statistical analysis

Spatial transcriptomic data were processed using Space Ranger and analyzed in Seurat following quality control and normalization. Downstream analyses included spatial domain identification, hepatic zonation characterization, cell-type deconvolution, identification of spatially variable genes, pseudotime analysis, ligand-receptor interaction inference, and weighted gene co-expression network analysis. Statistical analyses were performed using R and Python. Two-sided statistical tests were applied, with Benjamini-Hochberg correction for multiple comparisons where appropriate. A two-sided p-value < 0.05 was considered statistically significant.

Detailed methods are provided in the Supporting Information.

## Results

### Polymicrobial sepsis induces persistent hepatic injury and provides a framework for spatial transcriptomic profiling

To investigate the long-term hepatic consequences of acute systemic inflammation, we established a murine model of peritoneal contamination and infection (PCI)-induced polymicrobial sepsis (sham n = 8; sepsis n = 14, both sexes represented; **Figure 1A**). A subset of male mice was selected for spatial transcriptomic profiling (sham n = 3; sepsis n = 5). Their histopathological findings were representative of the injury patterns observed across the overall cohort.

**Figure 1.**
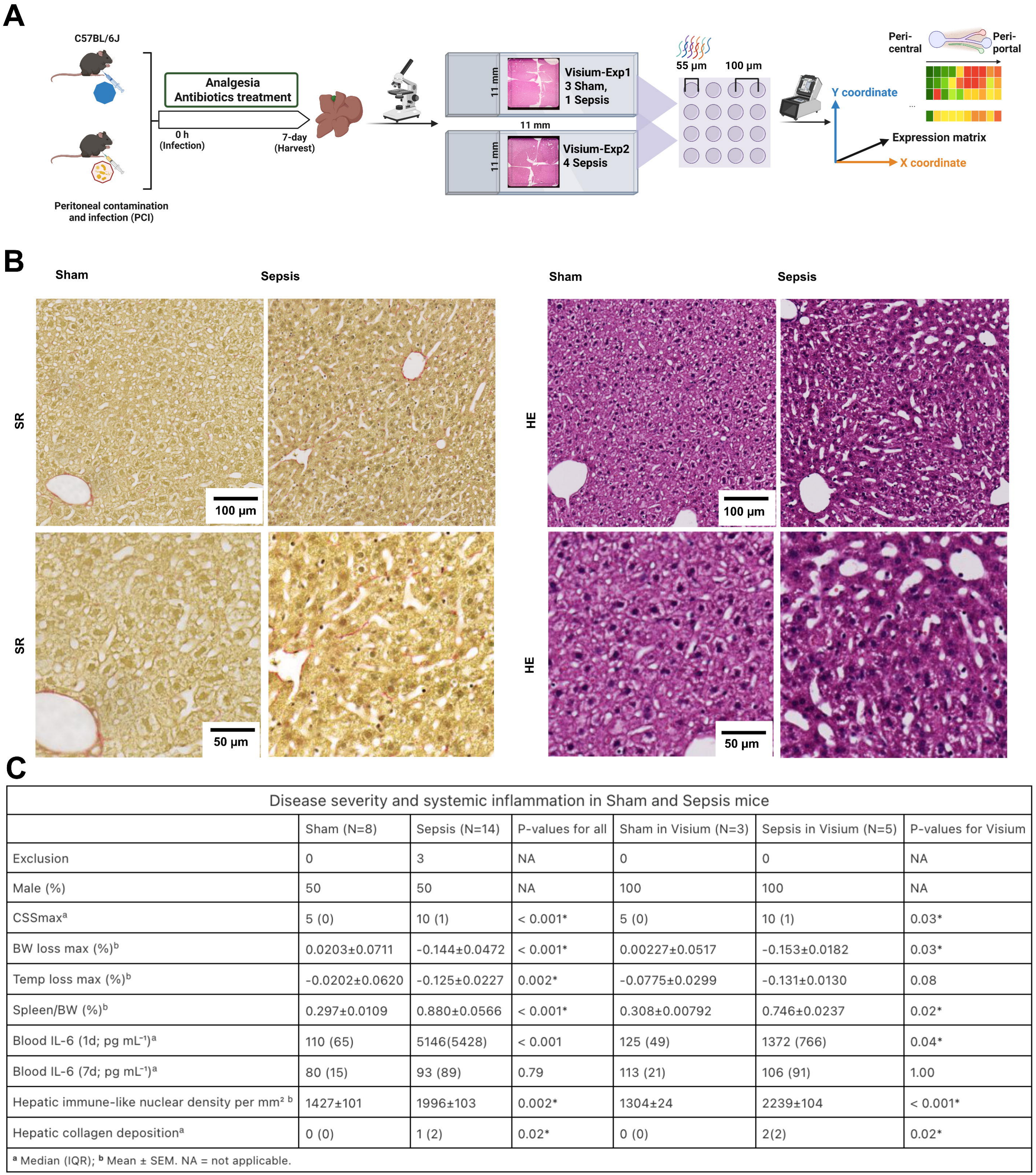
Experimental design and validation of the murine sepsis liver model. (A) Schematic of the peritoneal contamination and infection model in C57BL/6J mice with standardized supportive care. Livers from sham (n = 3) and septic (n = 5) male mice were profiled using the 10x Genomics Visium platform (55 µm spot resolution across 11 x 11 mm capture area) for spatial transcriptomic mapping. (B) Representative SR and HE stained liver sections. (C) Summary of systemic disease severity and hepatic injury parameters, including sex distribution, maximum clinical severity score (CSS), maximum body weight (BW) loss, maximum temperature (Temp) loss, spleen-to-body-weight ratio at day 7, circulating IL-6 concentrations at days 1 and 7 after infection, and hepatic immune-like nuclear density and collagen deposition at day 7.

At day 7 after infection, septic livers exhibited persistent histopathologic alterations. These included hepatocellular necrosis, sinusoidal congestion, and inflammatory cell infiltration, as assessed by hematoxylin and eosin staining (**Figure 1B**). Consistent with these findings, hepatic immune-like nuclear density was increased in septic mice compared with sham controls. This difference was observed in both the overall cohort (1996 ± 103 vs 1427 ± 101 nuclei mm^-2^, p = 0.002; **Figure 1C**) and the Visium subset (2239 ± 104 vs 1304 ± 24 nuclei mm^-2^, p < 0.001). Sirius red staining further revealed increased levels of hepatic collagen deposition in the overall septic cohort (score: 1 vs 0, p = 0.02). A similar increase was observed in the Visium subset (score: 2 vs 0, p = 0.02).

Systemic phenotyping confirmed the severity of the septic response throughout the 7-day observation period. Compared with sham controls, septic mice exhibited higher maximum clinical severity scores (p < 0.001 in the overall cohort; p = 0.03 in the Visium subset; **Figure 1C**). They also showed greater maximum body-weight loss (14–15%, p < 0.001/0.03). Hypothermia was evident, with maximum temperature decreases of 12.5–13% (p = 0.002/0.08). Splenomegaly was also observed, with spleen-to-body-weight ratios of 0.75–0.88% in septic mice (p < 0.001/0.02). Circulating IL-6 concentrations were markedly elevated on day 1 after infection (1,372–5,146 pg mL^-1^, p < 0.001/0.04), indicating a pronounced acute systemic inflammatory response. IL-6 levels subsequently declined by day 7. Notably, blood cultures collected at day 7 were negative, indicating the absence of detectable bacteremia at this time point. Nevertheless, hepatic histopathological alterations and increased collagen deposition persisted.

### Sepsis disrupts hepatic spatial zonation and metabolic organization along the lobular axis

To determine whether post-septic liver injury was accompanied by alterations in hepatic lobular organization, we first assessed the quality and spatial distribution of the Visium transcriptomic data across all eight tissue sections. Transcript complexity was comparable across tissue spots (**Figure S1A**), while oxidative phosphorylation module scores remained spatially detectable across biological replicates (**Figure S1B**).

Neighborhood-aware spatial clustering revealed nine transcriptional domains across the liver sections (**Figure 2A**), which were represented in both sham and septic samples (**Figure S1C**). These domains were then aligned along the central vein-to-portal vein (CV–PV) axis to establish nine molecular layers for spatial analysis (**Figure S1D**). The spatial distributions of representative zonation-associated genes, including *Cyp2f2*, *Hamp*, and *Slc1a2*, together with the predicted lobular zones, supported the assignment of these layers into pericentral (layers 1–2), midlobular (layers 3–5) and periportal (layers 6–9) regions (**Figure 2B**). This provided an anatomical reference for evaluating septic-associated changes in hepatic spatial organization.

**Figure 2.**
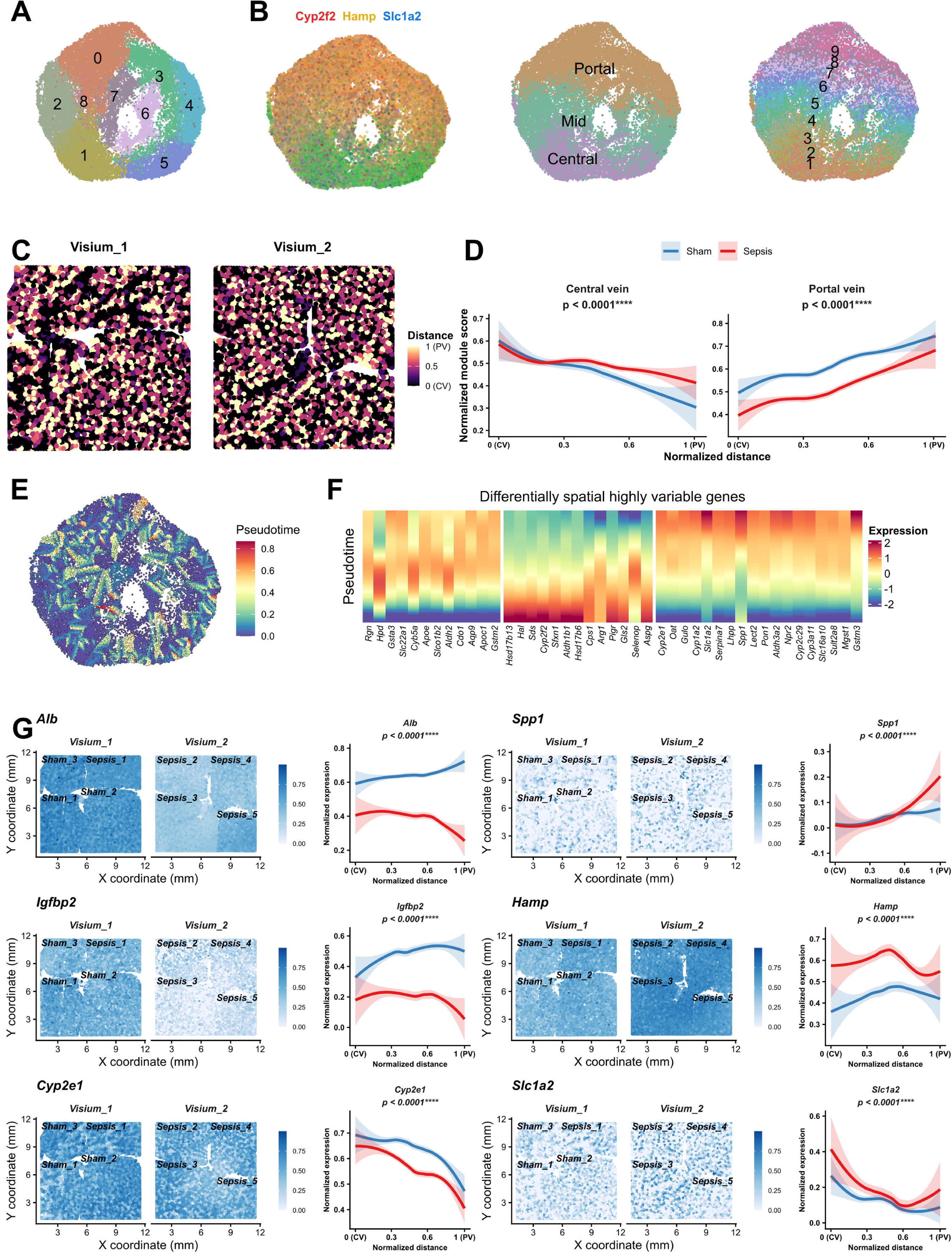
Spatial transcriptomic profiling resolves hepatic zonation gradients and reveals sepsis-associated alterations in lobular expression patterns. (A) UMAP embedding of Visium spots coloured by BANKSY-defined transcriptomic domains. (B) UMAP projections showing the expression of representative zonation-associated genes (*Cyp2f2, Hamp, Slc1a2*), the predicted lobular zones (pericentral, midlobular and periportal), and corresponding nine molecular layers. (C) Spatial maps showing the normalized distance along the central vein-to-portal vein (CV–PV) axis in two Visium sections (CV = 0; PV = 1). (D) Spatial profiles of pericentral and periportal module scores across the normalized CV–PV axis in sham and septic livers. (E) UMAP projection of Visium spots coloured by inferred pseudotime, illustrating the continuous transcriptomic trajectory across the liver tissue. (F) Heatmap showing the relative expression patterns of genes selected for differential spatial variability analysis, ordered along the inferred pseudotime continuum. Expression values were smoothed along pseudotime and standardized to gene-wise z-scores. (G) Spatial expression maps (left) and corresponding CV–PV expression profiles (right) of representative hepatic genes (*Alb, Spp1, Igfbp2, Hamp, Cyp2e1, Slc1a2*). Lines represent LOESS-smoothed profiles of the mean sample-level expression, and shaded bands indicate 95% confidence intervals around the fitted curves.

We next mapped the normalized distance along the CV–PV axis, assigning values of 0 and 1 to the central and portal veins (**Figure 2C**). In sham livers, periportal and pericentral module scores exhibited opposing spatial gradients, consistent with the established metabolic compartmentalization of the hepatic lobule. In septic livers, these zonation-associated profiles were altered, with an attenuation of the pericentral gradient and lower periportal module scores across much of the axis (**Figure 2D**). To further identify the spatial transcriptional patterns underlying these changes, we inferred a continuous transcriptomic trajectory (**Figure 2E**). Mapping genes selected for differential spatially variable genes along the inferred pseudotime continuum revealed distinct expression patterns, with many genes exhibiting spatial profiles consistent with lobular zonation (**Figure 2F**).

Analysis of individual hepatic genes further highlighted the extent of this remodeling (**Figure 2G**). The hepatocyte marker *Alb* showed lower expression across the lobular axis in septic than in sham livers. Conversely, *Spp1*, a gene associated with inflammatory responses and tissue remodeling, exhibited increased expression, particularly towards the periportal region. The iron-regulatory acute-phase gene *Hamp* was also elevated in septic livers, whereas *Igfbp2* expression was markedly reduced. Additionally, the zonated metabolic genes *Cyp2e1*, which encodes a xenobiotic-metabolizing cytochrome P450 enzyme, showed a reduced expression profile. In contrast, *Slc1a2*, which encodes a glutamate transporter, increased relative to sham ones.

### Sepsis alters hepatic cell-type composition and remodels intercellular signaling networks

To characterize changes in hepatic cellular organization following sepsis, we used robust cell type decomposition (RCTD) to estimate the relative contributions of different cell types to individual Visium spots and examine their spatial distribution across the lobular axis. The inferred cellular composition reflected the expected spatial organization of hepatocytes and non-parenchymal cells (NPCs), while revealing substantial differences between sham and septic livers (**Figure S2A–B**). The estimated hepatocyte contribution was lower in septic than in sham livers, decreasing from 90–92% in sham samples to 60–85% across septic samples (**Figure 3A**). This reduction was particularly evident in the pericentral compartment, where the relative abundances of pericentral hepatocyte decreased from 18% to 12% (p = 0.036), whereas the periportal hepatocytes remained comparatively preserved. Conversely, the overall NPC abundance increased from 8% in sham to 16% in septic livers (p = 0.036; **Figure 3B**), with higher contributions evident towards the periportal region (5–15% versus 20–35%). Among individual NPC populations, Kupffer cells (KCs) showed the most pronounced increase (1.1% versus 4.8%, p = 0.036). Smaller increases were also observed for large vein endothelial cells (LVECs, 0.5% versus 0.8%, p = 0.036), hepatic stellate cells (HSCs; 2.7% versus 3.3%, p = 0.04), and neutrophils (0.05% versus 0.3%, p = 0.036). In contrast, the estimated liver sinusoidal endothelial cells (LSECs) and cholangiocytes remained comparatively stable.

**Figure 3.**
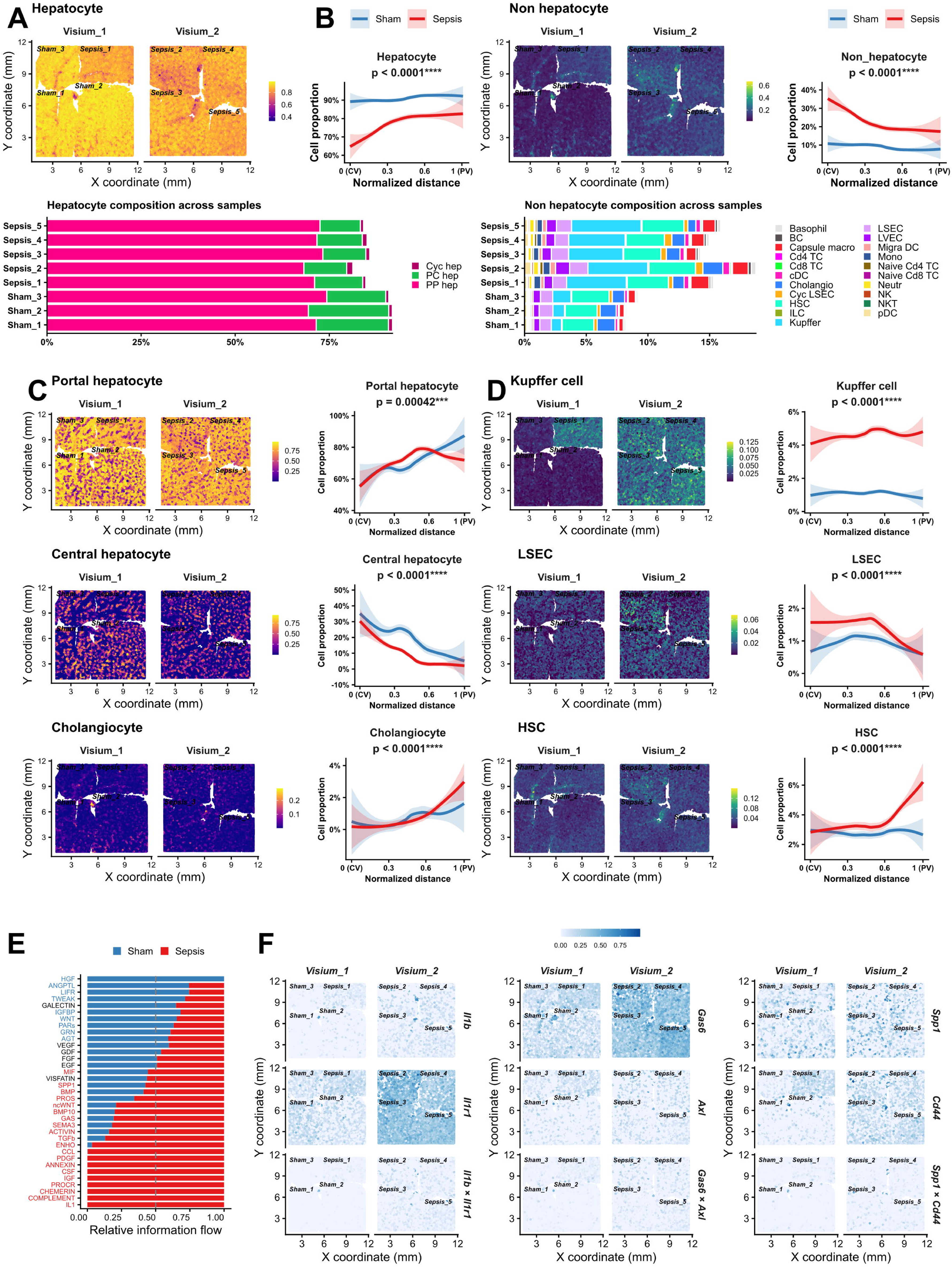
Sepsis is associated with spatial remodeling of hepatic cell-type composition and intercellular communication. (A–B) Spatial distributions and relative abundances of RCTD-resolved cell types across spots, showing (A) hepatocytes, and (B) non-hepatocytes populations along the central vein-to-portal vein (CV–PV) axis. (C–D) Relative abundances of representative cell types including (C) periportal hepatocytes (PP hep), pericentral hepatocytes (PC hep) and cholangiocyte, and (D) Kupffer cells (KC), liver sinusoidal endothelial cells (LSEC), and hepatic stellate cells (HSC). (E) Comparison of inferred intercellular enriched signaling information flow between sham and septic liver tissues. (F) Spatial distributions of selected ligand–receptor pairs, including *Il1b-Il1r1, Gas6-Axl, and Spp1-Cd44*. Lines represent LOESS-smoothed profiles of the mean sample-level expression, and shaded bands indicate 95% confidence intervals around the fitted curves.

Analysis along the CV–PV axis further revealed distinct spatial patterns of cellular remodeling. Periportal hepatocytes retained a relatively preserved contribution, whereas pericentral hepatocytes showed a consistently lower abundance across the central lobular region in septic livers (**Figure 3C**). Cholangiocytes exhibited an increased contribution towards the portal regions. Among NPC populations, KCs increased across the lobular axis (**Figure 3D**), while LSECs were enriched in central regions. HSCs exhibited a higher abundance towards the periportal domain. These changes in inferred cellular composition were accompanied by alterations in the spatial organization of predicted cell–cell communication. In sham livers, interactions patterns were more consistent with periportal hepatocyte–HSC communication, whereas septic livers showed enhanced hepatocyte–KC and across-zonal hepatocytes crosstalk (**Figure S2C**).

We next investigated whether these changes in cellular composition were accompanied by predicted intercellular signalings. Comparative ligand–receptor analysis revealed differences in the inferred information flow between sham and septic livers. Signaling pathways associated with tissue homeostasis and cellular maintenance, including HGF, ANGPTL, TWEAK, IGFBP, and WNT, showed reduced representation in septic livers, whereas inflammatory, chemotactic, and tissue-remodeling pathways, such as IL-1, complement, PDGF, TGF-β, SPP1, and MIF, showed increased representation (**Figure 3E**). These changes also exhibited spatial heterogeneity. In central regions, predicted Wnt-associated interactions, including *Wnt2–Fzd7/Fzd8* and *Rspo3–Lrp6/Lgr4/Sdc4*, were reduced in septic livers. In contrast, portal regions showed increased representation of adhesion- and extracellular matrix-associated interactions, including *Cdh1– Ptprm/Ptprj/Fgfr1*, *Spp1–Itgav/Itgb1/Itgb3/Itga9*, and *Mfge8–Itgb1/Pdgfrb/Itgb5*, consistent with a shift towards a tissue-remodeling-associated signaling microenvironment (**Figure S2D**). Finally, spatial expression analysis highlighted distinct inflammatory- and stress-associated ligand–receptor pairs, including *Il1b*–*Il1r1*, *Gas6*–*Axl*, and *Spp1*–*Cd44*, in septic liver sections (**Figure 3F**).

### Sepsis remodels hepatic metabolic zonation and promotes spatially distinct injury-associated programmes

To determine how sepsis alters the spatial regulatory landscape of the liver, we mapped the distribution of Wnt-, hypoxia- and Ras-associated transcriptional signatures along the continuous lobular axis. In sham livers, the activated and inhibited modules of each pathways exhibited well-defined porto-central gradients, whereas septic livers underwent a global reorganization across all six signatures (**Figure 4A**). Specifically, hypoxia- and Ras-activated scores were increased across the entire lobular axis in septic livers, whereas Wnt-activated scores displayed marked spatial enrichment in the periportal regions relative to sham. Conversely, the corresponding inhibited module scores were reduced throughout the lobule following sepsis. To resolve how these pathway-level shifts manifest at the single-gene level, we checked six representative genes: *Cldn2* for the Wnt-activated signature, *Cyp2f2* for Wnt-inhibited, *Pdk1* for hypoxia-activated, *Insig2* for hypoxia-inhibited, *Egr1* for Ras-activated and *Lipc* for Ras-inhibited (**Figure 4B**). Consistent with the loss of canonical periportal identity, *Cyp2f2* expression was abolished across the lobule in septic livers. *Insig2* and *Egr1* were markedly downregulated in sepsis, whereas *Cldn2* exhibited a blunted PV-to-CV gradient characterized by elevated pericentral expression. By contrast, *Pdk1* was selectively induced towards the periportal zone, while *Lipc* showed targeted depletion at the portal end.

**Figure 4.**
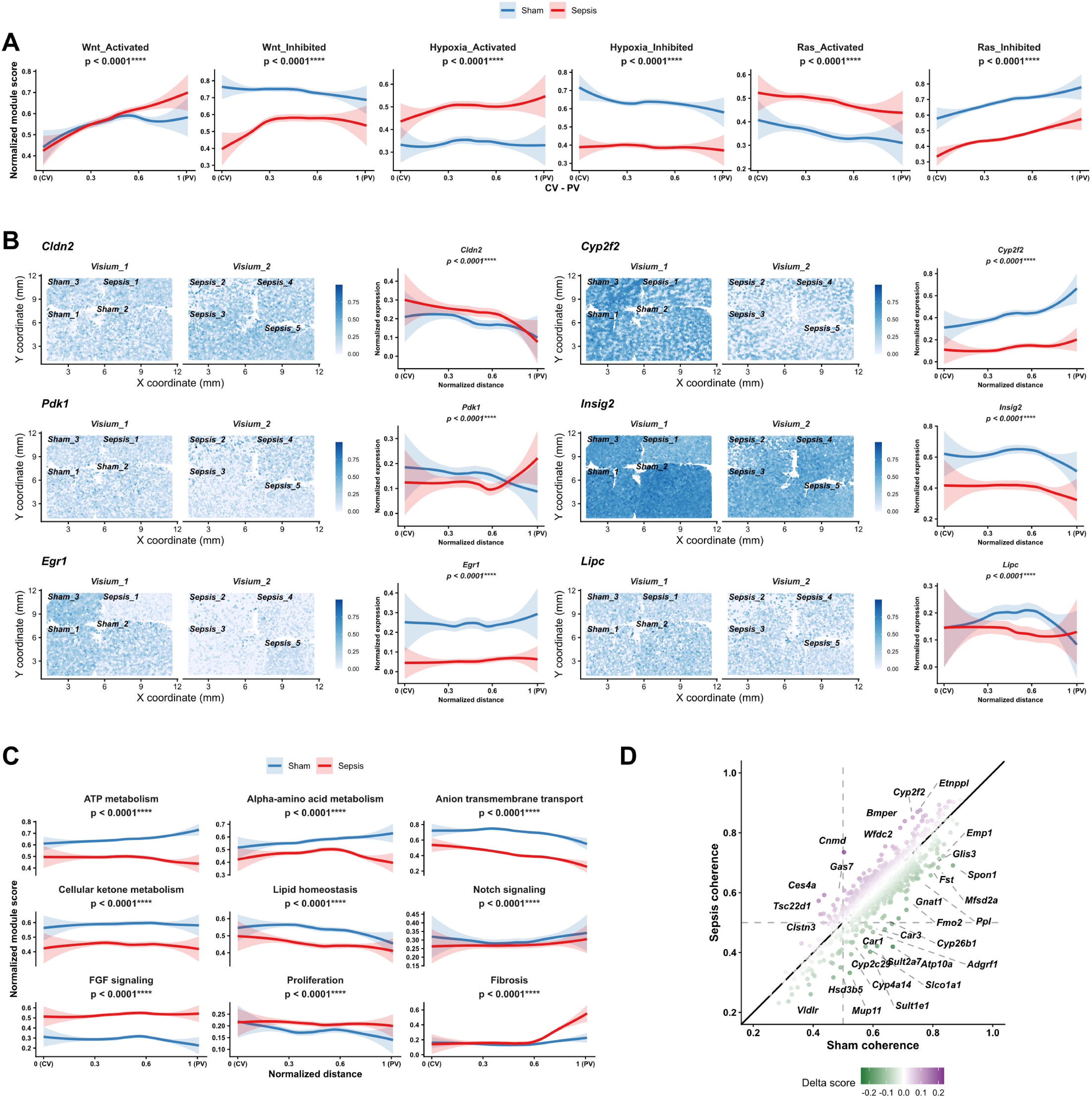
Sepsis remodels hepatic metabolic zonation and spatially redistributes transcriptomic coherence. (A) Line plots of normalized module scores showing the spatial distribution of regulatory-driven programs (Wnt, Hypoxia, and Ras) along the continuous central vein-to-portal vein (CV–PV) lobular axis in sham (n = 3, blue) and septic (n = 5, red) livers. (B) Spatial expression maps across Visium capture areas (Visium_1: Sham_1–3 and Sepsis_1; Visium_2: Sepsis_2–5; left) and corresponding CV–PV expression profiles (right) of representative regulatory markers: *Cldn2* (Wnt-activated)*, Cyp2f2* (Wnt-inhibited)*, Pdk1* (hypoxia-activated)*, Insig2* (hypoxia-inhibited)*, Egr1* (Ras-activated), and *Lipc* (Ras-inhibited). (C) Line plots profiling module scores for nine metabolic, homeostatic and tissue-remodeling pathway across the CV–PV axis. (D) Scatter plot comparing gene-level spatial coherence (STC; expression-weighted center of mass along the axis) between sham and sepsis. Points above the diagonal line indicate a shift towards the portal end in sepsis, whereas points below indicate a shift toward the pericentral end; dashed grey lines mark STC = 0.5, and points are colored by ΔSTC (STC_sepsis_ - STC_sham_). In (A–C), solid lines represent LOESS-smoothed mean sample-level trajectories, shaded bands indicate 95% confidence intervals, and p-values denote overall between-group differences along the lobular axis.

Pathway-level profiling further revealed extensive spatial disruption of core hepatic metabolic and tissue-remodeling programmes (**Figure 4C**). Key homeostatic modules, including ATP metabolism, alpha-amino acid metabolism, anion transport, cellular ketone metabolism and lipid homeostasis, were broadly attenuated across the lobular axis in septic livers, accompanied by loss of their physiological periportal enrichment. In contrast, fibroblast growth factor signaling and cellular proliferation scores were elevated throughout the lobule. Most notably, whereas the fibrosis-associated signature remained uniformly low in sham livers, it rose sharply within the periportal zone of septic livers, indicating spatially confined fibrogenic remodelling around the portal triad.

Complementary analyses extended these findings across additional cell-cycle, stress and metabolic networks (**Figure S3A**). In septic livers, inflammatory and immune-response as well as endoplasmic reticulum-stress signatures were elevated across the lobular axis, whereas S-phase and G2/M phase cell-cycle scores increased across pericentral and mid-lobular regions before declining at the portal end. Concurrently, metabolism of bile acid, fatty acid, alcohol and sulfur compound, alongside electron transport chain activity, were suppressed along the lobular axis. At the transcript level, inflammatory mediators (*Il1b*, *Il6* and *Padi4*) showed periportal induction while *S100a8* and *S100a9* were upregulated lobular-wise (**Figure S3B**). Core ER-stress effectors (*Hspa5*, *Xbp1*, *Ddit3*, *Atf4*, *Atf6* and *Ppp1r15a*), Wnt signaling components (*Wnt2*, *Rspo3*, *Fzd1*, *Fzd7* and *Fzd8*), cell-death regulators (*Mlkl*, *Bax* and *Prkca*) and aminotransferases (*Gpt* and *Got1*) all displayed spatial redistribution. Consistent with portal-centric matrix remodeling, extracellular matrix genes, including *Col1a1*, *Col3a1*, *Timp1* and *Loxl2*, as well as *Col4a3*, *Acta2*, *Fn1* and *Lox*, were altered with marked periportal induction.

Finally, to quantify shifts in the spatial positioning of individual transcripts, we compared spatial transcriptomic coherence (STC) between sham and septic livers (**Figure 4D**). Because STC defines the expression-weighted centre of mass along the lobular axis, higher values denote a portalward bias. Transcripts exhibiting the largest positive STC shifts in sepsis, including *Cyp2f2*, *Etnppl*, *Bmper*, *Wfdc2*, and *Cnmd,* reflecting residual or induced expression concentrated near the portal triad. Conversely, transcript showing pronounced negative STC shifts, most notably *Emp1*, *Sult1e1*, *Slco1a1, Atp10a, Cyp4a14*, and *Mfsd2a,* shifted toward the pericentral zone.

### Spatial co-expression modules reveal collapse of homeostatic zonation and expansion of fibroinflammatory remodeling in sepsis

To define the coordinated transcriptional networks underlying post-septic lobular remodeling, we performed high-dimensional weighted gene co-expression network analysis (hdWGCNA) and identified five spatial module zones (SMZ1–SMZ5) across the hepatic tissue landscape, each anchored by distinct hub genes (**Figure 5A**). Hallmark gene set enrichment analysis showed clear functional specialization across these co-expression modules (**Figure 5B**). SMZ1 and SMZ5 represented canonical homeostatic and metabolic programmes enriched for xenobiotic metabolism, fatty acid oxidation, bile acid metabolism, and oxidative phosphorylation. SMZ3 and SMZ4 captured adaptive metabolic and acute-phase stress programmes: SMZ3 combined core lipid, bile acid, heme and peroxisomal metabolism, whereas SMZ4 was enriched for coagulation, complement, and cholesterol homeostasis. In contrast, SMZ2 defined a fibroinflammatory and injury-remodeling module marked by TNF-α signaling via NF-κB, IL-6/JAK/STAT3 signaling, interferon responses, and epithelial-mesenchymal transition.

**Figure 5.**
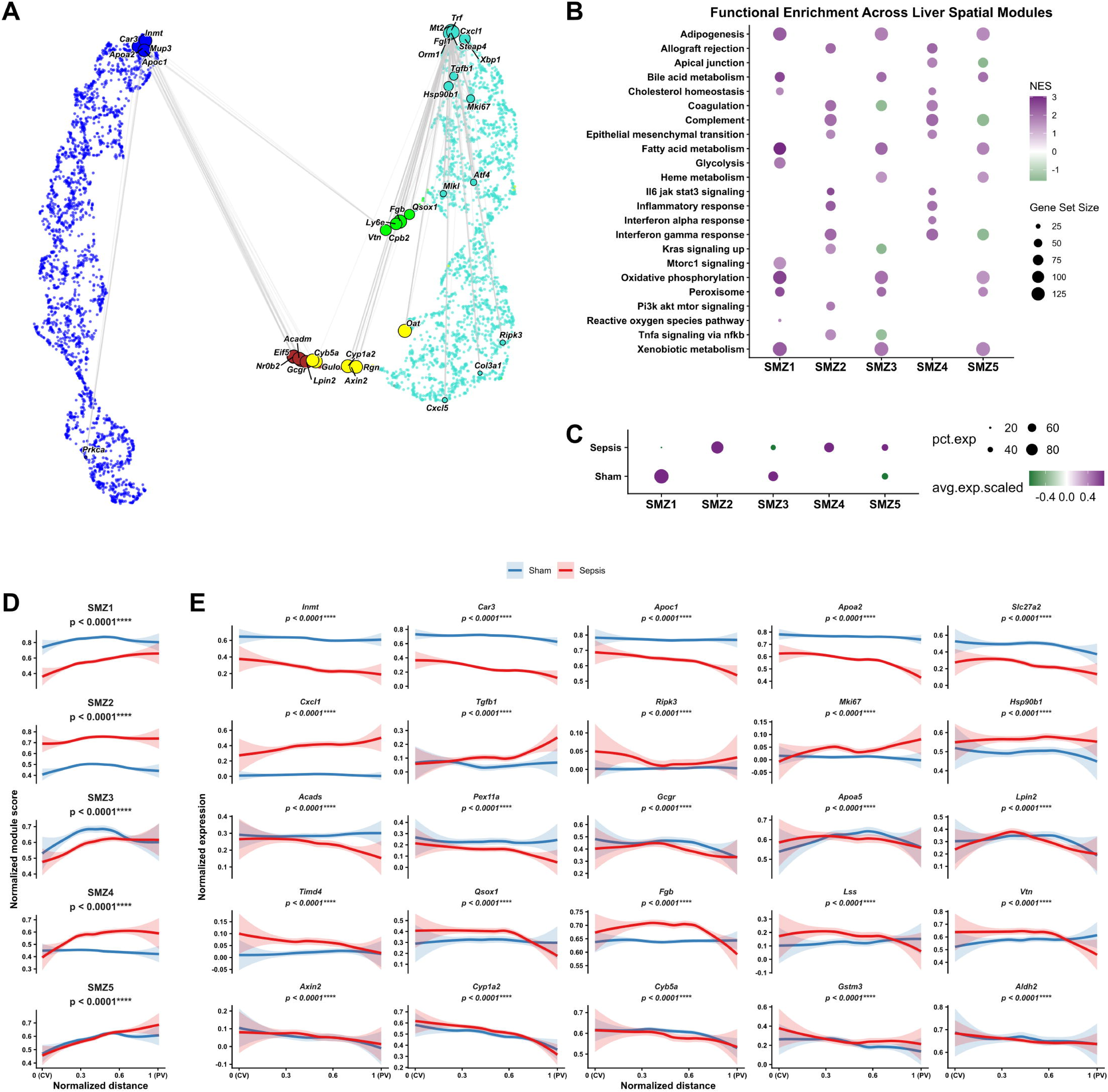
Spatial co-expression and zonation dynamics of liver transcriptomic modules in sepsis. (A) Co-expression network projection of five spatial module zones (SMZ1–SMZ5) identified by hdWGCNA, annotated with representative hub genes. Node size indicates module membership. (B) Dot plot showing Hallmark pathway gene set enrichment analysis for each SMZ. Dot color indicates the normalized enrichment score (NES) and dot size indicates gene set size. (C) Dot plot comparing SMZ expression (avg.exp.scaled) and percentage of expressing spots (pct.exp) between sham (n = 3) and septic (n = 5) livers. (D–E) Line plots tracking normalized (D) SMZ scores, and (E) representative module genes (five per SMZ) along the central-to-portal vein (CV–PV) axis in sham (blue) and septic (red) livers. Solid lines represent LOESS-smoothed mean sample-level trajectories, shaded bands indicate 95% confidence intervals, and p-values denote overall between-group differences across the lobular axis.

Comparing module activity between sham and septic livers revealed a global reorganization of the hepatic co-expression architecture (**Figure 5C**). Sepsis triggered marked suppression of both the pan-lobular homeostatic module SMZ1 and the pericentral metabolic module SMZ5, accompanied by robust expansion of the fibroinflammatory module SMZ2 and the stress-adaptive/acute-phase modules SMZ3 and SMZ4. Continuous spatial profiling along the lobular axis demonstrated that these shifts reflected profound disruption of physiological zonation (**Figure 5D**). In sham livers, SMZ1 maintained stable activity across the entire lobule, whereas SMZ5 exhibited a pericentral-to-periportal gradient peaking near the central vein. Following sepsis, SMZ1 was uniformly collapsed across the lobular axis, SMZ3 lost its pericentral enrichment, whereas SMZ5 showed *de novo* periportal induction. Conversely, SMZ2 and SMZ4 were induced across the lobule, with SMZ4 showing enrichment in mid-lobular and periportal regions, consistent with spatially compartmentalized metabolic and acute-phase adaptation.

Trajectory analysis of 25 representative transcripts (five per module) provided gene-level validation of this zonal reprogramming (**Figure 5E**). Within SMZ1, basal hepatocyte metabolic markers (*Inmt*, *Car3*, *Apoc1*, *Apoa2* and *Slc27a2*) were substantially depleted across the lobular axis in septic livers, including complete abolition of the physiological pericentral peak of *Car3*. Within SMZ2, effectors of neutrophil chemotaxis (*Cxcl1*), profibrotic signaling (*Tgfb1*), necroptosis (*Ripk3*), cell proliferation (*Mki67*) and endoplasmic reticulum protein folding (*Hsp90b1*) were induced across the lobule. Within SMZ3, genes regulating fatty acid β-oxidation (*Acads*), peroxisomal biogenesis (*Pex11a*), glucagon signaling (*Gcgr*), lipoprotein metabolism (*Apoa5*) and phosphatidate phosphatase activity (*Lpin2*) displayed decreased or zonally redistributed expression following sepsis. Within SMZ4, acute-phase, extracellular matrix and sterol-synthesis effectors (*Timd4*, *Qsox1*, *Fgb*, *Lss* and *Vtn*) were upregulated across the lobule. Finally, within SMZ5, canonical Wnt target and pericentral detoxification enzymes (*Axin2*, *Cyp1a2*, *Cyb5a*, *Gstm3* and *Aldh2*) lost their pericentral enrichment and flattened across the lobular axis, confirming the erosion of pericentral metabolic identity.

## Discussion

Spatial transcriptomic profiling revealed that polymicrobial sepsis persistently reprograms the hepatic lobule beyond the acute infectious phase. At day 7, despite microbiological clearance, septic livers retained histologic injury, early fibrotic remodeling, and broad disruption of canonical portal-central organization. Rather than reflecting a uniform residual stress response, post-septic injury was characterised by spatially structured remodeling, including the collapse of metabolic zonation, expansion of non-parenchymal cell populations, and rewiring of intercellular communication towards inflammatory and fibrotic states. Given the highly ordered architecture of the healthy hepatic lobule, these findings indicate that recovery from sepsis-associated liver injury likely requires not only resolution of inflammation and hepatocyte survival, but also the restoration of coordinated spatial liver function. Together, our data support a model in which persistent hepatic dysfunction after sepsis is sustained by localized microenvironmental remodeling rather than diffuse inflammation alone.

This interpretation aligns with the broader pathobiology of sepsis-induced liver injury. Systemic inflammation and intrahepatic injury represent related yet distinct pathological compartments: while the circulation delivers a systemic inflammatory insult, the liver functions locally as a metabolic and vascular filter exposed to hypoperfusion, hypoxia, and cellular stress. Clinically, sepsis-induced liver injury manifests as jaundice and cholestasis and is associated with metabolic failure and cell death.^34^ In murine acute sepsis, early intrahepatic responses involve heterogeneous populations of liver sinusoidal endothelial cells, Kupffer cells, and neutrophils.^10^ Single-cell studies further implicate macrophage polarization and neutrophil extracellular trap formation in shaping these responses.^11,12^ In parallel, the liver undergoes marked metabolic reprogramming towards catabolic stress.^35^ When this inflammatory-metabolic crisis is not fully resolved, it can create conditions conducive to longer-term remodeling and fibrogenic progression.^32^ Consistent with this framework, our model showed the initiation of a fibrotic cascade by day 7, progressing to established fibrosis by day 28 after infection.^33^ This trajectory reflects the severe clinical course of bacterial infection-precipitated acute-on-chronic liver failure during sepsis, which carries up to 70% 30-day mortality,^36^ driven in part by the activation of transcription factor C/enhancer-binding protein β within hepatocytes.^37^

A central finding of our study is that polymicrobial sepsis disrupts canonical zonation across the hepatic lobule. The architectural and functional integrity of the lobule depends on stromal-derived morphogens, including Wnt and Rspo3, which instruct hepatocyte identity and maintain immune equilibrium.^38-40^ In our dataset, sepsis did not induce a uniform transcriptional shutdown; instead, it caused regionally restricted erosion of metabolic specialization, marked by the loss of zonation-associated identity and the emergence of stress-adapted tissue states. The pericentral region is particularly vulnerable because it is enriched for xenobiotic metabolism and tightly dependent on oxygen gradients, rendering it susceptible to hypoxic and oxidative injury.^10^ Comparable spatial plasticity has been described in human liver fibrosis and ischemia-reperfusion injury.^41,42^ Thus, the post-septic liver is not simply damaged, but transcriptionally and spatially disorganized.

The spatial pattern of injury further indicates that post-septic remodeling is regionally structured rather than homogeneous. Zonal vulnerability is well recognised across liver diseases, although the affected compartment varies by aetiology. Cholangiopathies predominantly impair periportal hepatocytes, whereas toxic^24^ and viral injuries^30^ preferentially affect pericentral regions and disrupt local signaling programmes. Spatial bias likewise shapes chronic^30,31^ and neoplastic liver disease.^43^ In response, the liver mounts correspondingly localised regenerative programmes involving hepatic stellate and endothelial cells.^44^ Against this background, our observation that both pericentral and periportal regions exhibited altered niche composition and signaling suggests that septic injury destabilises the lobular axis more broadly than a single zone-restricted insult.

A second major finding was the emergence of spatially localised non-parenchymal remodeling niches. Deconvolution analyses indicated expansion of Kupffer cell, endothelial, hepatic stellate cell, and other stromal- or immune-associated populations in septic livers, accompanied by regional enrichment of inflammatory and matrix-remodeling programmes. These features point to a transition from a predominantly parenchymal homeostatic landscape towards a mixed immune-stromal repair environment. Importantly, hdWGCNA showed that these changes were not diffuse, but organised into coordinated regional modules. In particular, the fibroinflammatory and proliferative module SMZ2 defined a spatial niche in which parenchymal stress, inflammatory activation, and extracellular matrix-associated programmes were transcriptionally coupled. This module-level architecture reinforces the interpretation that post-septic remodeling is structured into biologically distinct microenvironments rather than reflecting non-specific residual activation.

The persistence of SMZ2-associated fibroproliferative niches following the clearance of viable bacteria suggests that acute sepsis shifts the liver from an antimicrobial defence state towards maladaptive repair.^45^ Under homeostatic conditions, intercellular communication preserves regional balance, in part through endothelial maintenance of stellate cell quiescence and spatially restricted niche signaling, including Wnt-Frizzled and Cxcl12-Cxcr4 axes.^41,46^ In our dataset, these homeostatic networks were replaced by a remodeled interactome dominated by inflammatory and profibrotic signaling. Ligand-receptor analysis identified enrichment of pathways such as Pdgfc-Pdgfra and Ccl2-Ccr2, which are linked to stromal activation, inflammatory recruitment, and fibroinflammatory niche maintenance.^41,46-50^ The spatial colocalization of Kupffer cell and stellate cell programmes around vulnerable parenchymal regions is therefore consistent with emergence of early fibrogenic niches resembling those observed in chronically remodeled human liver tissue.^46^

These niches are unlikely to represent merely a passive accumulation of reactive cells; rather, their co-expression structure reflects coordinated organization between stressed parenchyma and surrounding stromal and immune compartments. Within SMZ2-enriched regions, endoplasmic reticulum stress-associated transcripts such as *Hspa5*, *Atf4*, and *Xbp1*, together with necroptosis-related programs including *Ripk3*, support unresolved hepatocellular stress as a local driver of inflammatory remodeling.^51,52^ Prior studies have linked these stress and cell-death pathways to hepatic stellate cell activation, extracellular matrix deposition, and sustained inflammatory remodeling in injured livers.^53-55^ In this context, persistent parenchymal stress may reinforce a repair state progressively biased towards fibrotic remodeling rather than the restoration of normal lobular homeostasis.

Among the inferred signaling pathways, *Spp1* and *Mfge8* are of particular interest because both emerged as prominent nodes within these spatially restricted remodeling niches. Stress-associated macrophage-stromal crosstalk has been broadly implicated in sustaining fibroinflammatory responses across injured tissues, with Spp1 specifically linked to chronic liver injury.^56,57^ In our dataset, the spatial prominence of Spp1- and Mfge8-associated interactions suggests that these pathways mark microenvironments in which unresolved immune-mesenchymal communication becomes coupled to the loss of hepatocellular homeostasis. Although functional perturbation will be required to establish whether these pathways act as mechanistic drivers or secondary correlates, they represent compelling candidates for further investigation in post-septic maladaptive repair.

The liver retains substantial regenerative plasticity, raising the possibility that post-septic remodeling reflects an unstable equilibrium between repair and fibrosis rather than an irreversible state. Under homeostatic conditions, pericentral and periportal hepatocytes self-renew largely independently, relying in part on Kupffer cell-derived Wnt signaling to preserve zonation and support tissue maintenance.^58^ Under more severe injury, reciprocal regeneration across lobular zones can occur, including the expansion of pericentral Lgr5^+^ hepatocyte populations that contribute to restoring damaged periportal parenchyma.^20^ Our findings therefore suggest that successful recovery after sepsis depends not only on eradicating infection, but also on whether endogenous regenerative plasticity can overcome the stabilization of localised fibroinflammatory niches.

Several limitations of this study should be acknowledged. First, standard Visium spatial transcriptomics captures multicellular spots; integrating high-resolution histology and cellular segmentation approaches will be necessary to resolve spot-level data into single-cell and precise zonal coordinates.^59^ Second, regarding experimental layout across slides, Visium slide 1 contained three sham samples alongside one septic sample, whereas Visium slide 2 contained the remaining four septic samples; consequently, minor slide-to-slide technical variation cannot be entirely excluded, although per-sample normalization and the concordance of within-slide septic profiles argue against a systemic batch effect. Third, our cross-sectional design captures a single post-acute time point (day 7) and cannot define the temporal dynamics by which these remodeling niches emerge, stabilise, or resolve. Finally, spatial colocalization and ligand-receptor inference do not establish causality, and targeted in vivo perturbation studies, alongside validation in clinical tissue cohorts, will be required to confirm functional drivers and relevance to human post-septic liver disease.

## Conclusion

In conclusion, our findings demonstrate that the post-septic liver should be viewed as a recovering organ whose clinical trajectory depends on restoring local microenvironmental organization rather than achieving infection control alone. This spatial framework extends current concepts of sepsis-associated liver injury beyond acute damage and highlights localised repair failure as a key determinant of persistent organ dysfunction. Defining the molecular signals that distinguish adaptive regeneration from maladaptive fibrotic remodeling will be a critical next step for mechanistic and translational research.

## Acknowledgements

The authors sincerely thank Dr. rer. nat. J. Christopher Hennings (Institut für Humangenetik, Universitätsklinikum Jena) for his expert assistance with RNA integrity assessment using Bioanalyzer technology, and Jenny Halbauer (Klinik für Anästhesiologie und Intensivmedizin, Universitätsklinikum Jena) for her expertise in tissue sectioning for Visium library preparation.

## Author contributions

N.L.: Conceptualization, Methodology, Investigation, Data curation, Formal analysis, Software, Visualization, Writing – original draft. M.A. and U.D.: Methodology, Data curation, Visualization. L.V. and V.B.: Methodology, Investigation, Resources. O.S. and N.G.: Methodology, Investigation, Supervision. M.B.: Supervision, Resources, Project administration, Funding acquisition. D.K. and M.T.F.: Conceptualization, Methodology, Investigation, Formal analysis. H.M.D.: Conceptualization, Methodology, Formal analysis, Software, Supervision. A.T.P.: Conceptualization, Supervision, Resources, Project administration, Funding acquisition. All authors: Validation, Writing – review & editing, and approval of the final manuscript.

## Data availability statement

Raw sequence read (FASTQ files) generated in this study have been deposited in the NCBI sequence read archive under BioProject accession number PRJNA1545985 (review link: https://dataview.ncbi.nlm.nih.gov/object/PRJNA1545985?reviewer=93fn0nboko2v4ebid6eprq7tqu). Additional data supporting the findings of this study are available from the corresponding author upon request.

## Funding

The authors acknowledge the Deutsche Forschungsgemeinschaft (DFG, German research foundation) project numbers 316213987 (SFB 1278 "PolyTarget", project C06, D01 and B08), 542813223, 390713860, and Carl Zeiss Stiftung (CZS, nano@liver and P2021-00-007).

## Conflict of interest

The authors declare that the research was conducted in the absence of any commercial or financial relationships that could be construed as a potential conflict of interest.

## Abbreviations

ANGPTL: Angiopoietin-like protein
ATP: Adenosine triphosphate
BANKSY: Building aggregates with a neighborhood kernel and spatial information
CV–PV: Central vein-to-portal vein
EDTA: Ethylenediaminetetraacetic acid
ER: Endoplasmic reticulum
FFPE: Formalin-fixed paraffin-embedded
FGF: Fibroblast growth factor
H&E: Hematoxylin and eosin
hdWGCNA: High-dimensional weighted gene co-expression network analysis
HGF: Hepatocyte growth factor
HSCs: Hepatic stellate cells
IGFBP: Insulin-like growth factor-binding protein
IL-1: Interleukin-1
IL-6: Interleukin-6
JAK: Janus kinase
KCs: Kupffer cells
LOESS: Locally estimated scatterplot smoothing
LSECs: Liver sinusoidal endothelial cells
LVECs: Large vein endothelial cells
MIF: Macrophage migration inhibitory factor
NF-κB: Nuclear factor kappa-light-chain-enhancer of activated B cells
NPCs: Non-parenchymal cells
PBS: Phosphate-buffered saline
PCI: Peritoneal contamination and infection
PDGF: Platelet-derived growth factor
RCTD: Robust cell type decomposition
SALI: Sepsis-associated liver injury
SMZ: Spatial module zone
SPP1: Secreted phosphoprotein 1 (Osteopontin)
STAT3: Signal transducer and activator of transcription 3
TGF-β: Transforming growth factor-beta
TNF-α: Tumor necrosis factor-alpha
TWEAK: Tumor necrosis factor-related weak inducer of apoptosis
UMAP: Uniform manifold approximation and projection.

## Notes

### Competing Interest Statement

The authors have declared no competing interest.

