## Supplemental Materials for "Spatial recompartmentalization of the post-septic liver primes early fibrogenic remodeling"

Dr. Handan Melike Dönertaş: Middle East Technical University, Graduate School of Informatics, Department of Health Informatics, 06800, Ankara, Türkiye; [meliked@metu.edu.tr](mailto:meliked@metu.edu.tr)

Prof. Adrian Tibor Press: Jena University Hospital, Department of Anesthesiology and Intensive Care Medicine, Friedrich Schiller University Jena, Am Klinikum 1, 07747, Jena, Germany; [Adrian.press@med.uni-jena.de](mailto:Adrian.press@med.uni-jena.de)

### Materials and methods

**Animal experiment**

**Ethics and animal housing**. All animal experiments were conducted in accordance with German animal welfare regulations and were approved by the Thuringian State Administrative Office, Germany (UKJ-23-003). Use of human fecal material for induction of the murine sepsis model was authorized by the Ethics Committee of Friedrich Schiller University Jena (2019-1413-Material). C57BL/6J mice of both sexes, aged 8–12 weeks and weighing 20–30 g, were housed under specific pathogen-free conditions on a 12-h light/dark cycle at 22 °C and 40–50% relative humidity, with ad libitum access to standard chow and water.

**Sepsis model and supportive treatment**. Polymicrobial sepsis was induced using the established peritoneal contamination and infection (PCI) model.^1-3^ Human fecal slurry was prepared in sterile Ringer solution and administered by intraperitoneal injection to induce sepsis, resulting in 50% mortality within 48 h.^4^ All mice received oral Metamizole every 6 h for analgesia. Supportive therapy consisted of subcutaneous Meropenem in Ringer solution (10 mg kg^-1^) administered every 12 h beginning 6 h after infection, in accordance with the Minimum Quality Threshold in Pre-clinical Sepsis Studies (MQTiPSS) recommendations.^5^

**Randomization and reporting**. Mice were purchased from Janvier Labs (Route du Genest, 53940 Le Genest-Zaint-Isle, France) and acclimated for two weeks before experimentation, randomly assigned to cages. Blinding of sham and infected groups was not feasible because of the nature of the intervention. Animal experiments were reported in accordance with the animal research: reporting in vivo experiment (ARRIVE) guidelines.^6^

**Clinical monitoring and systemic measurements**

**Clinical monitoring**. Body weight was recorded once daily during the 7-day observation period. Body temperature was measured twice daily, and clinical severity was assessed four times daily using a standardized pre-clinical scoring system. ^4,7^

**Bacterial quantification in blood**. Bacteremia was assessed in blood samples collected at 7 days after infection. Samples were snap-frozen and stored at -80°C. For quantification of viable bacteria, blood was serially diluted in sterile PBS and plated on plate-counting Agar (APHA, ISO 4833:2003, Carl Roth, Germany). Plates were prepared in triplicate and incubated at 37°C for 48 h before colony-forming units (CFUs) were enumerated.

**ELISA for circulating IL-6**. Plasma samples collected at 24 h and 7 days after sepsis were stored at -80 °C. Circulating IL-6 concentrations were quantified using a mouse IL-6 ELISA kit (ELISA MAX™ Standard Set Mouse IL-6, #431301, BioLegend, USA) according to the manufacturer’s instructions. Optical density was measured at 450 nm with background correction at 570 nm using an EnSpire multimode plate reader (PerkinElmer, USA). IL-6 concentrations were calculated from a standard curve generated by four-parameter logistic regression. Each sample was measured in duplicate, and the mean value was used for further analysis.

**Tissue collection and processing**

**Blood and plasma collection**. At 24 h after infection, peripheral blood was collected from the tail vein. Blood was immediately mixed with 180 µL of 10 mmol L^-1^ EDTA (Invitrogen, #AM9260G, USA) in phosphate-buffered saline (PBS, Gibco, #15326239, UK) to prevent coagulation and centrifuged at 1,000 g for 10 min at room temperature. Blood volume was estimated by weighing collection tubes before and after sampling, and dilution factors were calculated accordingly. The resulting supernatant (diluted plasma) was collected and stored at -80 °C until analysis.^8,9^ At 7 days after infection, surviving septic mice were weighed and euthanized by intraperitoneal overdose of ketamine/xylazine. Whole blood was collected immediately by cardiac puncture and centrifuged at 1,000 g for 10 min to obtain plasma, which was stored at -80 °C until further use.

**Liver and spleen processing**. The right liver lobe was excised and snap-frozen in liquid nitrogen. The remaining liver was perfused *in situ* via the portal vein with ice-cold PBS at 2.5 mL min^-1^ using a peristaltic pump (Ismatec, Germany), with outflow through the incised heart and hepatic vessels. After 3 min of perfusion and visible blanching of the liver, PBS was replaced with freshly prepared ice-cold 4% paraformaldehyde (PFA, Carl Roth GmbH, #0335.1, Germany), and perfusion was continued until the tissue stiffened. The liver was then dissected into individual lobes, post-fixed in 4% PFA at 4 °C for 16 h, and processed for paraffin embedding.^10^ Spleens were excised and weighed, and the spleen-to-body weight ratio was calculated. Portions of spleen were washed in PBS, snap-frozen, and stored at -80 °C.

**Liver histopathology and staining**

**Tissue processing and RNA quality assessment**. Fixed liver tissues were processed and paraffin-embedded using a Leica TP1020 tissue processor (Leica Biosystems, Germany). The processing protocol included sequential dehydration, clearing, and paraffin infiltration in 40% ethanol for 30 min, 70% ethanol for 30 min, 96% ethanol for 45 min twice, 100% ethanol for 45 min twice, xylene for 60 min twice, and paraffin for 120 min twice. Tissues were then embedded in paraffin blocks and stored at 4 °C in the dark until further use. Formalin-fixed paraffin-embedded (FFPE) liver samples were sectioned at 3 µm using a Leica RM2165 microtome (Leica Biosystems, Germany). Total RNA was extracted from FFPE liver tissues using the NucleoSpin TotalRNA FFPE kit (Macherey-Nagel, #740982.10, Germany) according to the manufacturer’s instructions. RNA quality was assessed using the Agilent 2100 Bioanalyzer with the RNA 6000 Pico kit (Agilent, #5067-1513, USA) by determining the percentage of RNA fragments > 200 nucleotides (DV200). Samples with DV200 ≥ 30% were considered for sequencing.^11,12^

**Histological staining and imaging**. Mouse liver tissues collected 7 days after sepsis were processed as FFPE sections. Sections (3 µm) were stained with hematoxylin and eosin (H&E) and Sirius red (SR) according to the routine pathology laboratory protocol at Jena University Hospital. FFPE liver sections were deparaffinized, rehydrated, and fixed in formalin for 10 min, followed by dehydration in isopropanol. Sections were stained with Mayer’s hematoxylin (Dako, #S330930-2, Germany), differentiated and blued using bluing buffer (Dako, #CS70230-2, Germany), and counterstained with eosin (Sigma-Aldrich, #HT110216, Germany). Slides were mounted in 85% glycerol (Merck Millipore, #8187091000, Germany) and coverslipped. Collagen deposition was visualized by SR staining using a commercially available kit (Polyscience Europe GmbH, #24901, Germany) according to the manufacturer’s instructions.

Bright-field images were acquired at 10× magnification using a Nikon Ti2 microscope (Nikon, Germany). Stained slides were digitized using a slide scanner (L11600, Hamamatsu, Germany) with NDP.view2 Plus software (Version U12388-02) at 40x magnification.

**Immune infiltration**. Quantification of non-parenchymal/immune-cell-like cells was performed in QuPath (v0.6).^13^ For each section, a large annotation region was manually defined within representative liver parenchyma while excluding large vessels, non-hepatic tissue, image borders, out-of-focus areas, and regions with non-uniform staining.^14^ Cell detection was performed within annotated regions using QuPath’s Positive Cell Detection function on the hematoxylin optical density image. Detection parameters were optimized to identify small, hematoxylin-dense nuclei consistent with non-parenchymal and immune-cell-like populations. Automated detection results were visually inspected for each section to confirm appropriate segmentation and to minimize inclusion of hepatocyte nuclei or technical artifacts. Cell counts and associated object-level measurements were exported from QuPath, and annotation-level summary metrics were compiled for downstream statistical analysis.

**Fibrosis assessment**. Fibrosis was scored using a semi-quantitative 0–4 scale adapted for infection-driven liver fibrosis.^15,16^ Stage 0 indicated no abnormal fibrosis; stage 1 mild portal, peri-sinusoidal, or peri-lesional collagen deposition; stage 2 more extensive portal expansion and/or peri-sinusoidal fibrosis in multiple lobular regions without bridging; stage 3 bridging fibrosis between portal tracts, central veins, or inflammatory foci; and stage 4 cirrhosis-like nodular transformation with thick fibrous septa.

**Liver spatial transcriptomics**

**Sample selection and experiment design**. Male mice were selected for spatial transcriptomic profiling based on phenotypic and histological metadata, specifically systemic IL-6 levels alongside severe hepatic injury and fibrosis evaluated by H&E and SR staining. A total of eight biological replicates (three sham controls and five sepsis models) were analyzed. To ensure technical consistency, all liver tissues were processed in parallel utilizing strictly standardized protocols for sectioning, staining, permeabilization, library preparation, and sequencing. Samples were arrayed across two 10x Genomics Visium slides (four capture areas per slide): Slide 1 contained three sham replicates and one sepsis replicate (Sham 1, Sham 2, Sham 3, and Sepsis 1), whereas Slide 2 contained the remaining four sepsis replicates (Sepsis 2, Sepsis 3, Sepsis 4, and Sepsis 5).

**FFPE Visium workflow**. Selected FFPE liver sections were processed at the EMBL Genecore Center (Heidelberg, Germany) using the 10x Genomics Visium CytAssist FFPE workflow (10x Genomics, #1000523, USA). Sections were mounted on Superfrost Plus glass slides (Thermo Fisher Scientific, #22037246, USA), deparaffinized, and stained with H&E. Bright-field images were acquired using a Nikon Ti2 microscope. Coverslips were then removed, and sections were subjected to hematoxylin destaining and decrosslinking according to the 10x Genomics demonstrated protocol (#CG000520).

Probe hybridization, extension, and library construction were performed according to the Visium FFPE User Guide (#CG000495). Spatially barcoded libraries were generated and sequenced using on an Illumina NovaSeq 6000 platform using paired-end dual-index sequencing (28 bp for read 1, 50 bp for read 2, and 10 bp each for i7 and i5 indexes).

**Computational analysis**

**Spatial transcriptomics preprocessing**. Raw sequencing data were processed using Space Ranger (10x Genomics; v3.1.2). FASTQ files were demultiplexed, aligned, and quantified using the count workflow with the mm10-Reference-2020-A mouse genome and the mm10-2020-A probe set (v1.0), generating spot-barcoded gene expression matrices linked to histological images. Manual tissue alignment and region selection were performed in Loupe Browser (v9.0.0) and Semla (R v1.3.1)^17^ to define individual liver samples. Visium capture areas were imported into Seurat (R v5.2.0)^18^ using Load10X_Spatial. For quality control, spots with > 500 and < 8,000 detected genes (nFeature_Spatial) and < 200,000 unique molecular identifiers (nCount_Spatial) were retained. Each sample was normalized independently using SCTransform with regression of nFeature_Spatial, and normalized Seurat objects were retained for downstream analysis. The final dataset comprised 40,366 spots and 19,465 detected genes.

**Spatial embedding and clustering**. To infer spatial tissue domains and local cell-type-associated structure, neighborhood-augmented representations were generated for each sample using BANKSY (R v0.1.5),^19^ which integrated spot-level gene expression with spatial coordinates. Sample-wise datasets were subsequently harmonized using Harmony (R v0.1).^20^ Principal component analysis (PCA) was performed using RunPCA in Seurat, and the first 30 principal components were used for uniform manifold approximation and projection (UMAP). Graph-based clustering with FindNeighbors and FindClusters at an optimized resolution of 0.4, which identified nine unsupervised clusters. Clusters were annotated and visualized using SeuratExtend (R v1.2.0).^21^

**Variable genes and spatial coherence analysis**. Highly variable genes (HVGs) were identified using FindVariableFeatures in Seurat, and spatially variable genes (SVGs) were detected using FindSpatiallyVariableFeatures with Moran’s I. To quantify disease-induced shift in gene expression along the porto-central axis, a spatial transcriptomic coherence (STC) metric was calculated for identified SVGs. For each gene in each sample, STC was defined as the expression-weighted center of mass along the continuous porto-central distance. Analyses were restricted to genes detected in ≥ 75% of biological replicates per condition, and differences between sham and sepsis samples were quantified as ΔSTC.^22,23^

**Cell-type deconvolution**. Cell-type composition was inferred using robust cell-type decomposition (RCTD) in spacexr (R v2.2.1).^24^ A published single-cell and single-nucleus RNA-seq reference atlas of the mouse liver was used to define cell-type-specific expression signatures.^25,26^ RCTD was run in multi-cell mode with doublet_mode = "full" to account for the multicellular composition of Visium spots. Spot-level gene counts were modeled as Poisson mixtures of reference cell-type expression profiles, and cell-type proportions were estimated by maximum likelihood.

**Spatial cell-cell communication analysis**. Condition-specific alterations in intercellular communication were assessed using CellChat (R v2.2.0.9001).^27^ Communication probabilities were calculated for curated mouse ligand-receptor pairs, and differential signaling networks were compared between conditions. Significant differential interactions were defined at p < 0.05, and signaling pathways were ranked by overall information flow, defined as the cumulative interaction weight, to identify pathway-level perturbations.

Ligand–receptor (LR) pairs were annotated using CellChatDB.^27^ For each Visium section, spots were assigned to predefined spatial layers and randomly partitioned into 50 subgroups per layer to enable variance estimation. For each LR pair and subgroup, a spatial interaction score was calculated as the product of the mean ligand and receptor expression within the same layer. Spatially zonated LR pairs were identified across layers using the Kruskal–Wallis test. Significant interaction from individual biological replicates were aligned across conditions to generate a cohort-level interaction matrix. Mean interaction scores per layer were row-scaled and visualized by unsupervised hierarchical clustering with pheatmap to resolve condition- and layer-specific intercellular communication patterns along the lobular axis.

**Spatial ligand–receptor co-expression analysis**. To characterize the spatial co-expression patterns of selected ligand–receptor pairs, normalized gene expression values were extracted from the spatial transcriptomic data at the individual Visium spot level. Ligand expression was independently min–max normalized across spots. For interactions involving multiple receptor genes, receptor expression was summarized using the geometric mean of the normalized expression values across the specified receptors, followed by min–max normalization. A composite ligand–receptor co-expression score was then calculated for each spot as the product of the normalized ligand and receptor scores and subsequently rescaled to a range of 0–1. The spatial distributions of ligand expression, receptor expression and the composite co-expression score were visualized separately across individual samples using spatial feature maps. This approach was used to assess the spatial correspondence between ligand- and receptor-expressing regions and to identify areas exhibiting relatively high ligand–receptor co-expression.

**Cell-type pair co-occurrence analysis**. RCTD-derived cell-type weights obtained were used to characterize the dominant cell-type composition of individual Visium spots. For each spot, the two cell types with the highest estimated weights were identified and assigned as the dominant cell-type pair. The occurrence of each pair was subsequently quantified across spots within individual samples. Pair frequencies were expressed as a percentage of the total number of analysed spots per sample to account for differences in the number of retained spots. The most frequent cell-type pairs were then used to characterize and compare spatial co-occurrence patterns between sham and septic livers.

**Gene signature scoring**. Spatial oxidative phosphorylation competence and hepatocellular mitochondrial functional status were assessed using a 12-gene nuclear-encoded mitochondrial signature comprising *Uqcrc1, Uqcr10, Ndufa2, Ndufb10, Ndufab1, Cox6c, Cox7a2l, Surf1, Timmdc1, Abhd14b, Ociad1, and Ebag9*.^28^ Functional liver zonation gene sets were curated from a benchmark single-cell spatial liver atlas,^29^ included Wnt-activated (n = 810), Wnt-inhibited (n = 193), hypoxia-activated (n = 95), hypoxia-inhibited (n = 45), Ras-activated (n = 43), and Ras-inhibited (n = 50) modules.

Additional bioenergetic signatures included anion transmembrane transport (n = 83), ATP metabolic process (n = 51), organic acid catabolic process (n = 47), alcohol metabolism (n = 46), sulfur compound metabolic process (n = 40), α-amino acid metabolism (n = 35), generation of precursor metabolites and energy (n = 28), organic anion transport (n = 28), fatty acid metabolism (n = 25), electron transport chain (n = 24), purine-containing compound metabolism (n = 18), cellular ketone metabolism (n = 16), arachidonic acid metabolism (n = 13), lipid homeostasis (n = 12), acylglycerol metabolic process (n = 9), and endoplasmic reticulum (ER) stress (n = 8). Morphogen and developmental signaling modules included canonical Wnt/β-catenin (n = 7), non-canonical Wnt (n = 7), Notch signaling (n = 10), FGF signaling (n = 10), and bile acid metabolism (n = 6).

Microenvironmental activation states and cell dynamics were quantified using gene signatures for inflammatory and immune response (n = 18), fibrosis (n = 12), proliferation (n = 10), and canonical S- and G2/M- phases cell cycle programs.^30^ For each Visium spot, module scores were calculated using AddModuleScore in Seurat and incorporated into the metadata matrix.

**Spatial zonation mapping**. Hepatic lobular zonation was annotated using established pericentral (PC) and periportal (PP) landmark signatures. The PC module comprised 39 genes (*Akr1c6, Aldh1a1, Aldh3a2, Car3, Ces1c, Csad, Cyb5a, Cyp1a2, Cyp2a5, Cyp2c29, Cyp2c37, Cyp2c40, Cyp2c50, Cyp2c54, Cyp2e1, Cyp3a11, Cyp4a10, Cyp4a14, Glul, Gsta3, Gstm1, Gulo, Lect2, Mgst1, Mup11, Mup15, Mup16, Mup17, Mup18, Oat, Pon1, Rgn, Rnase4, Slc1a2, Slc22a1, Slco1b2, Sord, Ugt1a10, Ugt2b1*), whereas the PP module comprised 36 genes (*Alb, Aldh1b1, Aldob, Apoa4, Apoa5, Apoc2, Arg1, Asl, Ass1, C9, Cdh1, Cyp2f2, Etnppl, Fbp1, G6pc, Gls2, Gnmt, Hal, Hp, Hpx, Hsd17b6, Hsd17b13, Mfsd2a, Mup20, Pck1, Pigr, Rida, Sds, Selenbp2, Selenop, Serpina1c, Serpina1e, Tdo2, Trf, Ugt2b38, Uox*).^29,30^ PC and PP module scores were used to order spots along the porto-central axis, and spots were stratified into nine equal pseudo-layers. Layers 1–2 were defined as PC-proximal, layers 3–5 as mid-lobular, and layers 6–9 as PP-proximal.^31^

To refine zonation assignment, portal and central vein anchor spots were first defined within each sections as the spots with the highest PP and PC module scores. Euclidean distances from each spot to the nearest portal and central vein anchor spots were calculated using fast nearest-neighbor search in FNN (R v1.1.4.1). For each Visium sample, spots were assigned a continuous zonation distance based on spatial coordinates (coor_x, coor_y) using 1-nearest neighbor classification.^32^ Distances were normalized from 0 to 1, with values near 0 indicating proximity to central vein regions and values near 1 to portal regions. Spot-level module scores for genes or pathways of interest were then evaluated across pseudo-layers to quantify spatial expression gradients.

**Spatial trajectory and pseudotime analysis**. Spatial trajectory analysis was performed using Monocle 3 (R v1.4.26) to characterize the organization of transcriptional states across the hepatic tissue.^33^ The Seurat object was converted into a Monocle 3 cell data set, followed by size factor estimation and PCA using the first 30 components. The existing UMAP embedding from the Seurat analysis was transferred to the Monocle 3 object, after which spots were clustered using `cluster_cells` and a principal graph was learned using `learn_graph`. Pseudotime values were subsequently calculated using `order_cells` to arrange Visium spots along the inferred transcriptomic trajectory. Genes selected on the basis of differential spatial high variability between sham and septic livers were visualized along the inferred pseudotime continuum. For heatmap visualization, expression profiles were ordered according to spot-level pseudotime and smoothed along the trajectory. The heatmap was used to visualize the relative expression patterns of the selected genes across the inferred trajectory, rather than changes in pseudotime itself.

**Spatial co-expression network analysis**. High-dimensional weighted gene co-expression network analysis (hdWGCNA) was performed using hdWGCNA (R v0.4.10).^34^ After exclusion of low-quality genes, BANKSY-normalized expression data were used for network construction. Genes were selected with SetupForWGCNA() based on the top 5% of expression across spots, and metaspots were generated with MetaspotsByGroups() by aggregating spots within biological samples. Signed WGCNA was constructed using Pearson correlation, with a soft-thresholding power of 4 selected according to scale-free topology criteria. The adjacency matrix was converted to a topological overlap matrix, and gene modules were identified by hierarchical clustering and dynamic tree cutting. Modules with similar eigengenes were merged, and module eigengenes were calculated at the first PC of each module.

Gene set enrichment analysis (GSEA) was performed for each spatial co-expression module, excluding the grey background module. Genes were ranked by intramodular connectivity and tested against the Mus musculus Hallmark gene set collection from molecular signatures database (MSigDB) using clusterProfiler (R v4.18.4).^35^ Analysis was restricted to gene sets containing 5–500 genes, and top enriched pathways were visualized according to normalized enrichment score magnitude.

**Statistical analysis**

**Sample size estimation**. Sample size was initially guided by a power analysis for survival outcomes using a two-sided log-rank test with α = 0.05 and 80% power. Based on previous experiments, mortality in sham mice was assumed to be negligible (~5%), whereas sepsis mortality was expected to range from 20% to 50% within 48 h, resulting in an estimated sample size of 5–15 mice per group. For ethical reasons, interim evaluations were performed after each experimental run to minimize animal use. For spatial transcriptomics, sample size was additionally determined by feasibility with the sepsis model rather than by separate formal a priori power calculations.

**General statistical analysis**. All statistical analyses were performed in R (v4.5.1) and Python (v3.10). Statistical tests were selected according to data distribution, variance structure, and experimental design. Data normality was assessed using the Shapiro-Wilk test. Normally distributed data are presented as mean ± standard errors of mean (SEM), whereas non-normally distributed data are presented as median ± interquartile range (IQR). Comparisons between two groups were performed using two-sided Student t-tests, or Wilcoxon rank-sum tests, as appropriate. Multiple-testing correction was applied using the Benjamini-Hochberg false discovery rate (FDR) method for high-dimensional analyses, including spaitally variable gene detection, differential ligand-receptor interactions, and gene-set enrichment analyses; spot-level trajectory comparison were reported with nominal p values and were complemented by the sample-level (per-mouse) robustness analysis. Each sample was aggregated by averaging spot-level scores within each of the nine spatial layers or distance, and then compared the resulting per-mouse profiles between sham and septic mice.

**Spatial trend visualization and regression modeling**. To statistically evaluate and visualize the non-linear zonation trajectories between experimental groups along the central-to-portal axis, generalized additive models (GAMs) were applied using mgcv (R v1.9-4).^36^ The models evaluated normalized spatial module scores utilizing a parametric term for the experimental condition to assess global expression shifts, and a condition-specific smooth interaction term (via cubic regression splines) to model the spatial shape of the gradients. Spatial expression profiles with 95% confidence intervals were visualized based on the fitted GAM smooths. Statistical significance was defined as p < 0.05.

### Supplementary figure legends

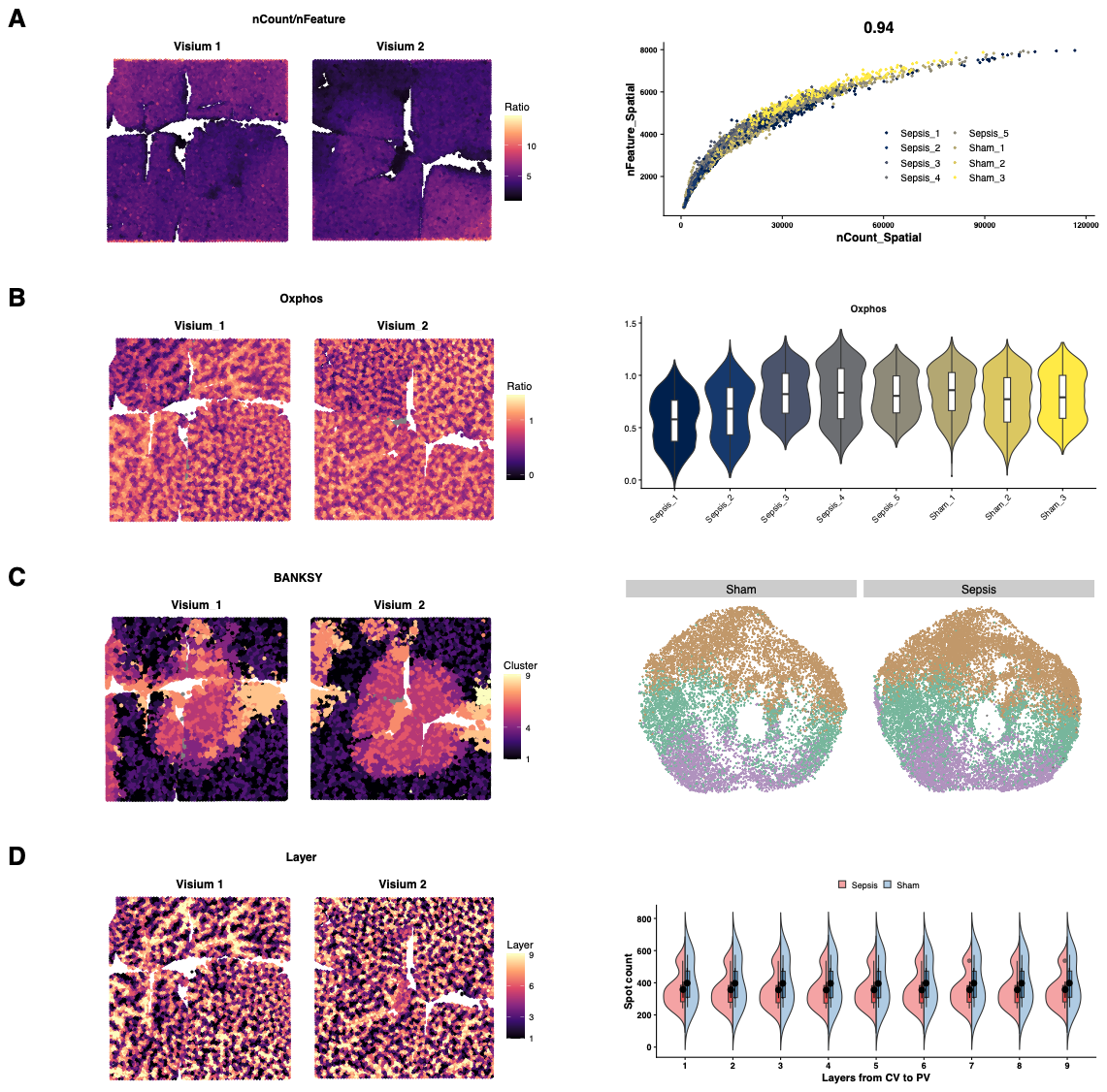

**Figure S1. Quality control, spatial clustering, and molecular layering of liver spatial transcriptomics data.** (A) Spatial distribution of the transcript complexity ratio (nCount/nFeature) across Visium tissue sections (left), alongside a scatter plot demonstrating the overall Pearson correlation between total transcript counts and detected unique genes across all sham and sepsis replicates (right). (B) Spatial mapping (left) and sample-level distribution (right) of an oxidative phosphorylation (Oxphos) module score, calculated using a curated mitochondrial gene panel (*Uqcrc1, Uqcr10, Ndufa2, Ndufb10, Ndufab1, Cox6c, Cox7a2l, Surf1, Timmdc1, Abhd14b, Ociad1, Ebag9*). (C) Spatial projection of unsupervised BANKSY clustering revealing 9 distinct spatial domains (left), and corresponding Uniform Manifold Approximation and Projection (UMAP) embeddings stratified by Sham and Sepsis cohorts (right). (D) Spatial delineation of 9 progressive molecular layers spanning the central-to-portal vein axis (left), and split violin plots quantifying the total spot count distribution within each structural layer between Sham and Sepsis conditions (right).

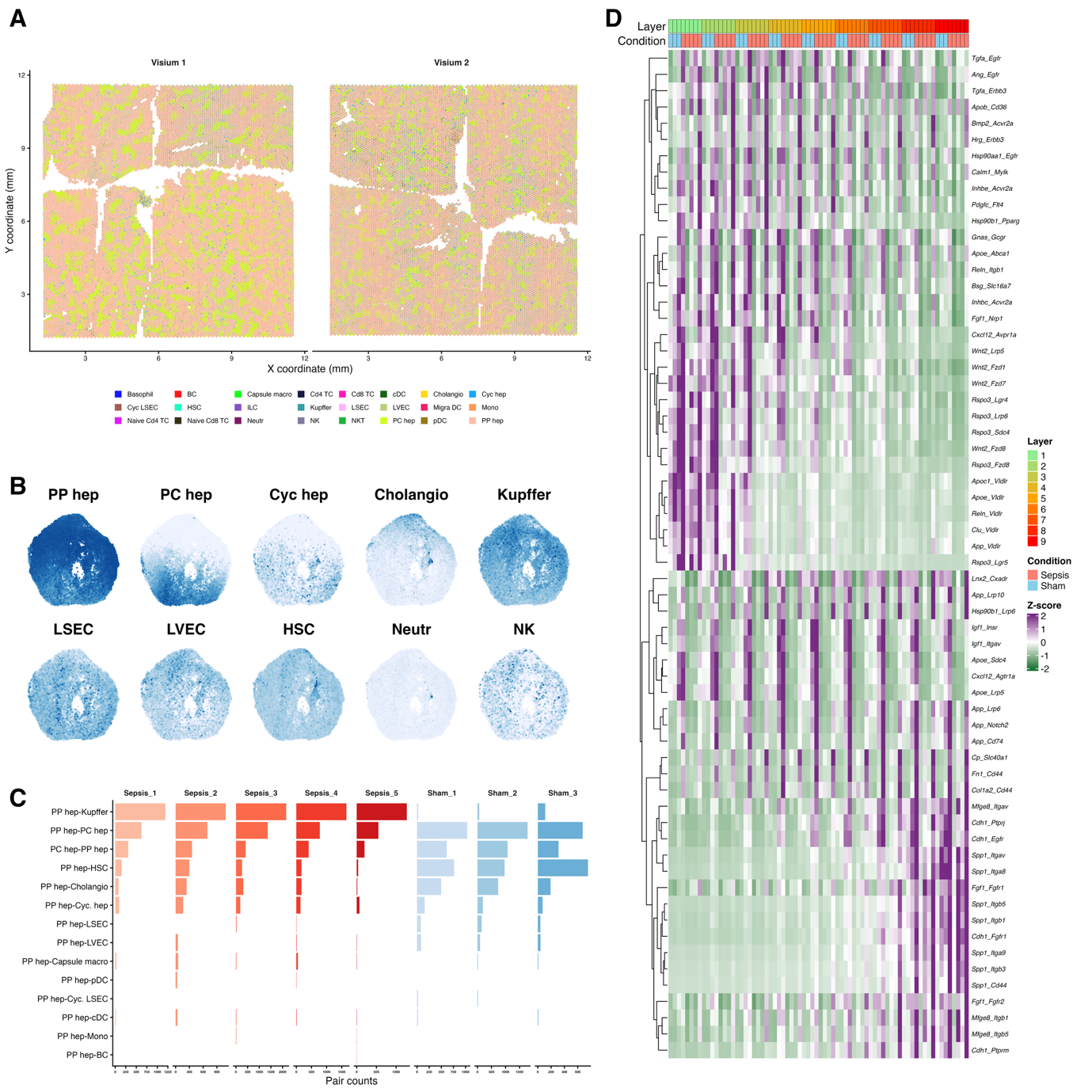
**Figure S2. Spatial cell-type composition and intercellular communication across the lobular axis.** (A) Spatial scatter plots mapping the distribution of 24 distinct cell types across spatial coordinate grids for tissue sections, paired with a comprehensive color-coded cell type legend. (B) Spot-level spatial intensity distribution maps depicting regional densities of major hepatic cell populations, including periportal hepatocytes (PP hep), pericentral hepatocytes (PC hep), cycling hepatocytes (Cyc hep), cholangiocytes (Cholangio), Kupffer cells, liver sinusoidal endothelial cells (LSEC), large vein endothelial cells (LVEC), hepatic stellate cells (HSC), neutrophils (Neutr), and natural killer cells (NK). (C) Bar plot displaying quantified cell-cell interaction pair counts for specific cellular pairs across individual biological replicates in the sepsis and sham groups. (D) Row-scaled Z-score heatmap illustrating ligand-receptor interaction pairs clustered along hierarchical row trees across 9 spatial layers and experimental conditions, accompanied by top column metadata annotations for layers and condition.

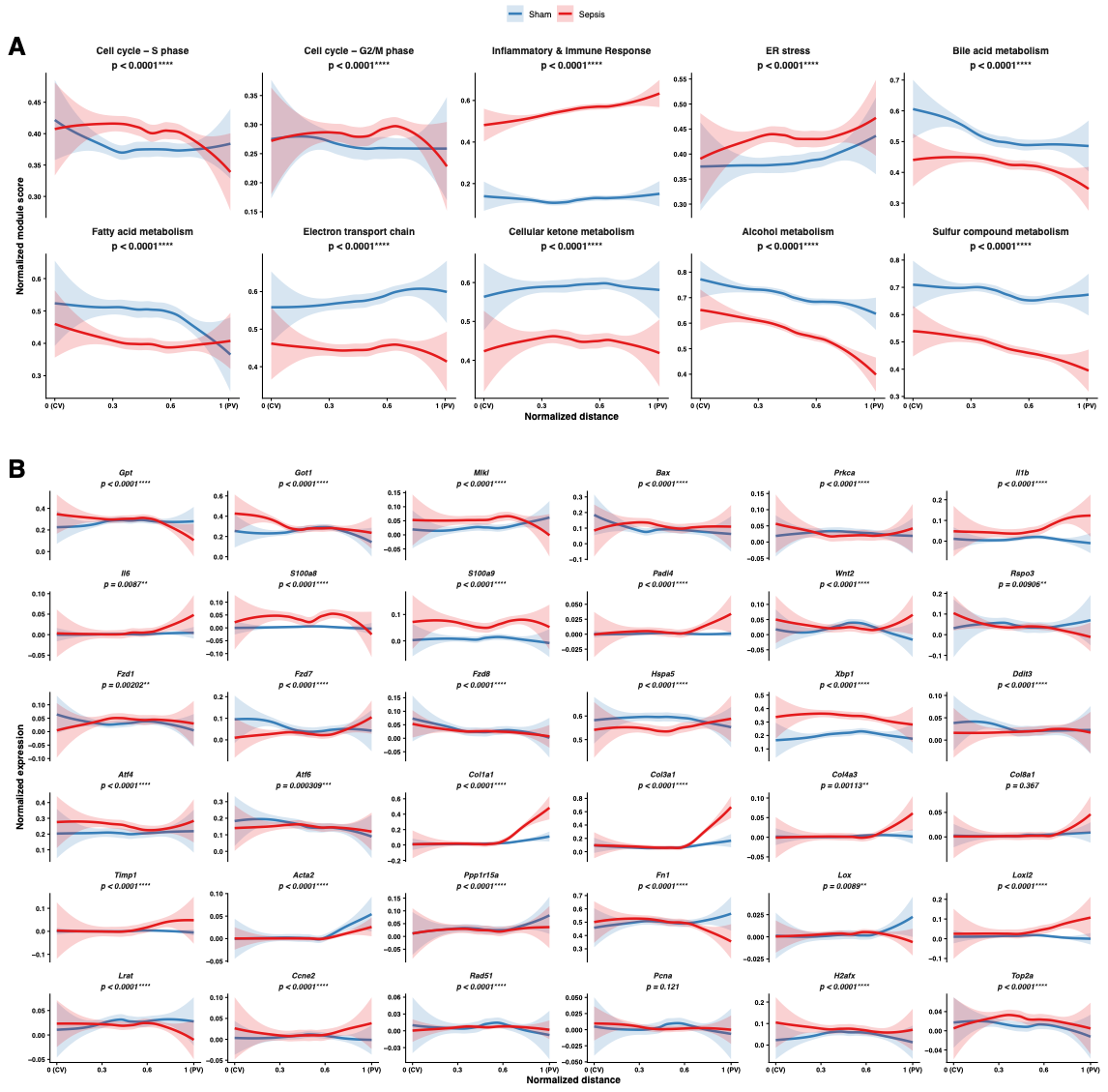
**Figure S3. Sepsis-associated changes in metabolic, inflammatory, stress-response and tissue-remodeling programmes along the hepatic lobular axis**. (A) Spatial profiles of normalized module scores for ten biological pathways along the continuous central vein-to-portal vein (CV–PV) axis in sham (n = 3, blue) and septic (n = 5, red) livers. (B) Spatial expression profiles of 36 representative transcripts along the CV–PV axis. Lines represent LOESS-smoothed profiles of mean sample-level expression, shaded bands indicate 95% confidence intervals around the fitted curves, and p-values denote between-group difference across the lobular axis.
